# Comparative single-cell analysis reveals morphological heterogeneity in the mammalian ovarian stroma

**DOI:** 10.64898/2026.12.04.771392

**Authors:** Abigail Fennell, Aubrey Converse, Shweta S. Dipali, Pratik Kamat, Mary Zelinski, Francesca E. Duncan, Jude M. Phillip

## Abstract

The ovarian stroma comprises heterogeneous cell populations, including fibroblasts, immune cells, vascular cells, and ovarian surface epithelium, that support follicle development and ovarian function. However, stromal cell heterogeneity across mammalian species remains poorly defined. Here, we applied single-cell morphological profiling to ovarian stromal cells isolated from rhesus macaque ovaries to provide the first nonhuman primate analysis of this kind. Enriched primary stromal cells, stained to visualize nuclear and cellular morphology, were analyzed by high-content imaging and machine learning. This approach identified eight distinct morphological clusters characterized by differences in cell shape, size, and cytoskeletal protein expression. We also observed distinct cluster distributions between cells from the ovarian cortex and medulla, indicating that morphological profiling can distinguish stromal cells from these compartments. Integration of the primate data with previously published mouse ovarian stromal profiles revealed both conserved and species-specific morphological patterns. Together, these findings establish a framework for single-cell characterization of mammalian ovarian stromal heterogeneity and provide a translational foundation for studies of reproductive biology.

**GRAPHICAL ABSTRACT:** 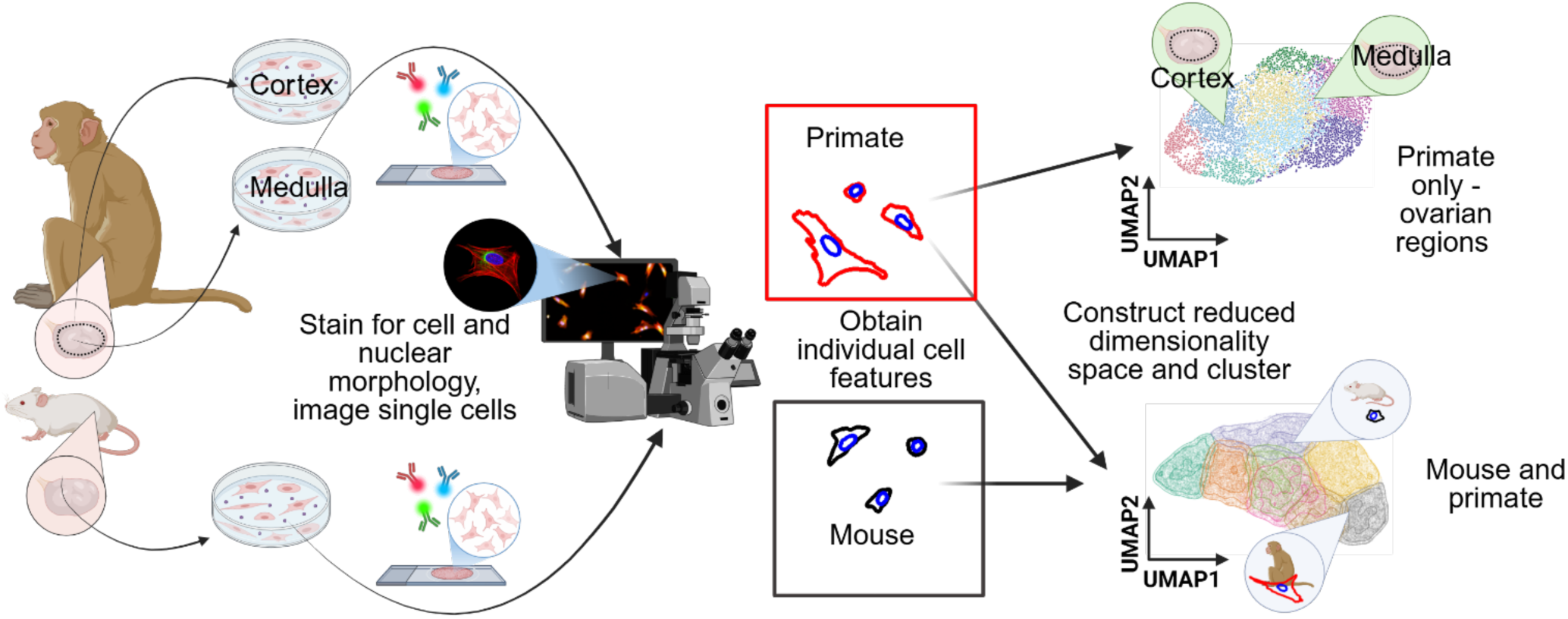

## INTRODUCTION

Ovarian follicles, each consisting of a germ cell surrounded by companion somatic cells (Mescher 2018; Kinnear et al. 2020), give rise to mature oocytes through oogenesis and folliculogenesis and produce sex hormones that regulate multiple downstream organ systems (Adashi 1994). Follicles develop within the ovarian stroma, a complex tissue composed of immune cells, fibroblasts, smooth muscle cells, blood and lymphatic vessels, ovarian surface epithelium, nerves, and extracellular matrix (Kinnear et al. 2020). The ovarian stroma is increasingly recognized as an active regulator of ovarian function, with roles in follicle activation, follicle growth and maturation, and ovulatory wound healing and repair (Tingen et al. 2011; Gamwell et al. 2012; Grubliauskaitė et al. 2023). Recent advances in single-cell and spatial transcriptomics have begun to reveal the molecular complexity and heterogeneity of this compartment (Jiang et al. 2024; Wei et al. 2023; Devrukhkar et al. 2025; Huang et al. 2025).

In parallel, cell morphology analysis is emerging as a high-throughput, cost-effective approach for profiling adherent cells at single-cell resolution (Phillip et al. 2017; Phillip et al. 2021). This method combines high-content imaging, segmentation, and quantification of structural features, including cell and nuclear sizes and shapes. These measurements can capture cellular heterogeneity and reflect functional states, disease progression, and drug response (Wu et al. 2015; Phillip et al. 2021). Furthermore, high-content cell morphology analysis is increasingly being applied to study ovarian aging, breast cancer metastasis, and senescence (Wu et al. 2020; Kamat et al. 2025; Dipali et al. 2026). Such studies highlight morphology as a useful approach for defining diverse cell populations while preserving information on heterogeneity and rare cell states.

When we previously applied single-cell morphological profiling to the mouse ovarian stroma, we identified eight distinct morphological clusters derived from the native ovary (Dipali et al. 2026). Here, we extend this analysis to the rhesus macaque, a more relevant model for humans because both species are mono-ovulatory and share similar ovarian architecture, including distinct cortical and medullary regions. Using our established single-cell profiling pipeline, we segmented cell and nuclear boundaries based on F-actin and DNA staining and quantified F-actin and vimentin expression in individual cells. This approach distinguished stromal cells from the ovarian cortex and medulla and enabled robust comparison of ovarian stromal morphology across mouse and primate species. Altogether, our findings provide a framework for mapping ovarian stromal heterogeneity at single-cell resolution across mammals.

## MATERIALS AND METHODS

### Ovarian tissue samples and histology

Rhesus macaque ovaries were obtained from the Oregon National Primate Research Center (ONPRC) after necropsy from two females, a 15-year-old animal (menstrual cycle day 17) and an 8-year-old animal (cycle stage unavailable). The ovaries were cut into quarters, placed in SAGE OTC Holding Media (Cooper Surgical, Trumbull, CT), and shipped to Northwestern University at 4°C for immediate processing. Cold transport of ovarian tissue is well established and preserves tissue function (Duncan et al. 2016). All animal procedures were approved by the ONPRC Institutional Animal Care and Use Committee.

For histology, ovaries were fixed in 4% paraformaldehyde for 24 hours at 4°C, equilibrated in 4% sucrose for 24 hours at 4°C, and stored in 70% ethanol before processing and embedding. Sections (5 µm) were stained with Harris hematoxylin and eosin by an automated staining system (Leica Biosystems, Deer Park, IL). Whole sections were imaged on an EVOS M7000 Cell Imaging System (Thermo Fisher Scientific, Waltham, MA) under a 20× objective and stitched with EVOS software. High-magnification images were acquired on a Nikon Eclipse E600 microscope (Nikon, Melville, NY) with 20× and 60× objectives and a SPOT Insight 2.0 megapixel color camera (SPOT Imaging, Sterling Heights, MI).

### Ovarian stromal cell isolation and culture

Primary stromal cells were isolated either from separated cortex and medulla or from whole ovarian tissue. For compartment-specific isolation, tissue quarters were sectioned into 500 µm slices on a Stadie-Riggs Tissue Slicer before being cut into 2 to 3 mm pieces in dissection medium consisting of L15 (Gibco, Waltham, MA) supplemented with 1% fetal bovine serum (FBS) and 0.5% penicillin-streptomycin. For whole-tissue isolation, the slicing step was omitted, and tissue was cut directly into 2 to 3 mm pieces. Tissue fragments were digested in αMEM GlutaMAX (Gibco) containing 0.1% bovine serum albumin, 1× insulin-transferrin-selenium, 40 µg/mL Liberase DH, 82 U/mL collagenase IV, and 0.2 mg/mL DNase I for 35 to 60 min at 37°C in 5% CO_2_, with trituration every 15 min. Digestion was stopped by adding filter-sterilized FBS to a final concentration of 10%. Cells were filtered through a 40 µm strainer, pelleted at 300×g for 5 min, treated with ACK lysis buffer for 1 min to remove red blood cells, washed with PBS, and resuspended in DMEM/F12 containing 10% FBS and 1% penicillin-streptomycin. Plated cells were incubated overnight at 37°C in 5% CO_2_ to enrich stromal cells and remove oocytes and dead cells.

### Single-cell immunofluorescence staining and imaging

For morphological profiling, stromal cells were detached with 0.05% trypsin-EDTA, seeded at 6,500 cells/cm² onto glass slides or 18 mm coverslips coated with 50 µg/mL collagen I (Corning, Corning, NY) for 90 min at 37°C, and washed twice with PBS. Cells were then fixed in 4% paraformaldehyde for 12 min, permeabilized with 0.01% Triton X-100 for 12 min, and blocked with 1% bovine serum albumin in PBS for 45 min. Cells were stained with anti-vimentin antibody (1:50, Cell Signaling Technology, #5741) for 1 h, followed by Alexa Fluor 488 secondary antibody (1:100, Invitrogen, #A32731TR), rhodamine phalloidin (1:50, Invitrogen, #R415), and CellMask Orange plasma membrane stain (1:10,000, Invitrogen, #H32713) for 1 h. Cells were mounted in Vectashield containing DAPI (Vector Laboratories, Newark, CA) and imaged on a Leica Stellaris 5 confocal microscope by using 405, 488, and 568 or 647 nm laser lines. Standard images were acquired at 20× magnification (1024 × 1024 pixels, 0.568 µm/pixel) and high-magnification images at 63× oil (NA 1.4, 0.035 µm/pixel).

### Image analysis and morphological feature extraction

We analyzed images using CellProfiler (Stirling et al. 2021), with DAPI to define nuclei and phalloidin to define cell boundaries. We used in-house pipelines to refine segmentation and generate high-quality, nonoverlapping, single-cell masks (Kamat et al. 2025). Cells touching two or more neighbors were excluded. Vimentin and actin intensities were quantified on a per-cell basis. In total, >7,700 primate cells and 40,000 mouse cells were analyzed. CellProfiler was used to extract basic features such as cell and nuclear area, and an in-house pipeline was used to quantify additional shape- and cytoskeleton-related features (Kamat et al. 2025; Engels et al. 2023; Phillip et al. 2017). After removing duplicate, negative, and infinite values, we retained 288 features for downstream analysis. Features were log-transformed and standard-scaled before principal component analysis. We used the first six principal components, explaining 75% of the variance, to generate a Uniform Manifold Approximation and Projection (UMAP) embedding. Then, we grouped cells by unsupervised k-means clustering. The optimal number of clusters was determined by minimizing inertia and maximizing silhouette values, and clusters were ordered by ascending cell size. We morphologically profiled primate cells alone, mouse cells alone, and the combined dataset. UMAP and k-means models were fit in Python and saved using joblib, then projected onto the alternate dataset to compare cell populations across species and assign cells to the most similar predefined clusters.

### Statistics and software

Groups were compared by two-sided Mann–Whitney U tests, with *p*<0.05 considered significant. Analyses were conducted in Python 3.11.3 by using pandas 1.5.3, matplotlib 3.7.1, seaborn 0.12.2, numpy 1.24.3, scipy 1.10.1, and scikit-learn 1.2.2.

## RESULTS AND DISCUSSION

Rhesus macaque ovaries showed a clear anatomical distinction between the dense outer cortex, where primordial follicles reside, and the more vascularized inner medulla, where larger growing follicles are located (**Figure 1A**), allowing precise dissection. Both compartments displayed marked cellular heterogeneity *in situ*, suggesting diverse cell types and states (**Figure 1B, C**). **Figure 1D** illustrates the method used to isolate the ovarian primary stromal cells and further explore this heterogeneity.

**Figure 1.**
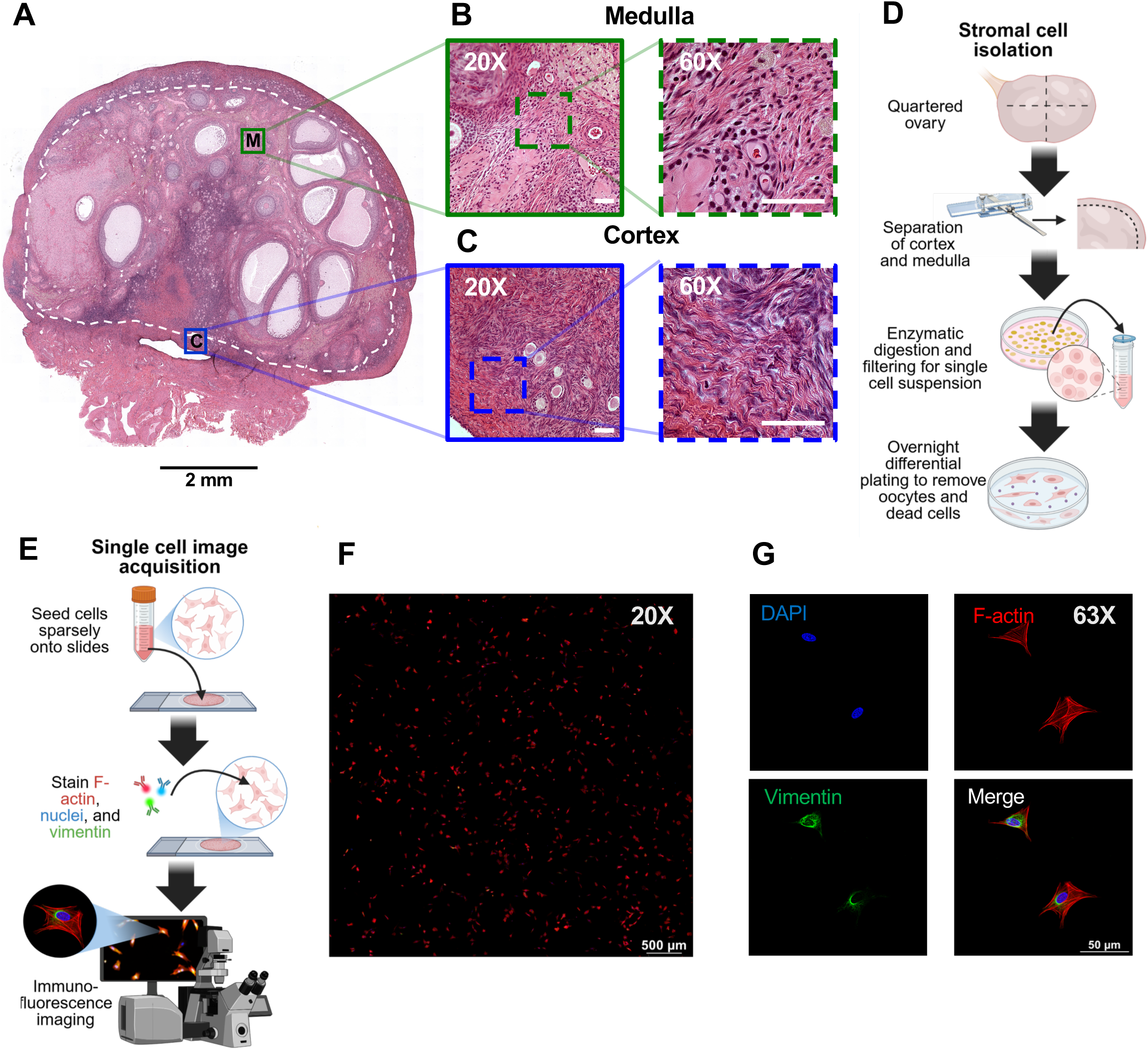
Workflow from tissue-level to single-cell analysis. (**A**) Representative hematoxylin- and eosin-stained rhesus macaque ovary showing the boundary between cortex (C) and medulla (M). (**B, C**) Higher-magnification views of medulla and cortex histology. **(D)** Workflow for isolating primate ovarian stromal cells from tissue samples. (**E**) Workflow for single-cell morphology and biomarker analysis by immunofluorescence imaging. (**F, G**) Representative immunofluorescence images of primate ovarian stromal cells at 20× and 63× showing combined cortical and medullary samples. Figures 1D and E created in BioRender.

Single-cell immunofluorescence imaging (**Figure 1E**), revealed substantial variation in F-actin and vimentin organization, as well as differences in cell morphology (**Figure 1F, G**). Through image processing and computational analysis (**Figure 2A**), we extracted more than 250 morphological features, including cell and nuclear size, shape, and F-actin organization (Wu and Phillip et al. 2015), together with fluorescence intensity features for F-actin and vimentin (total of 288 features).

**Figure 2.**
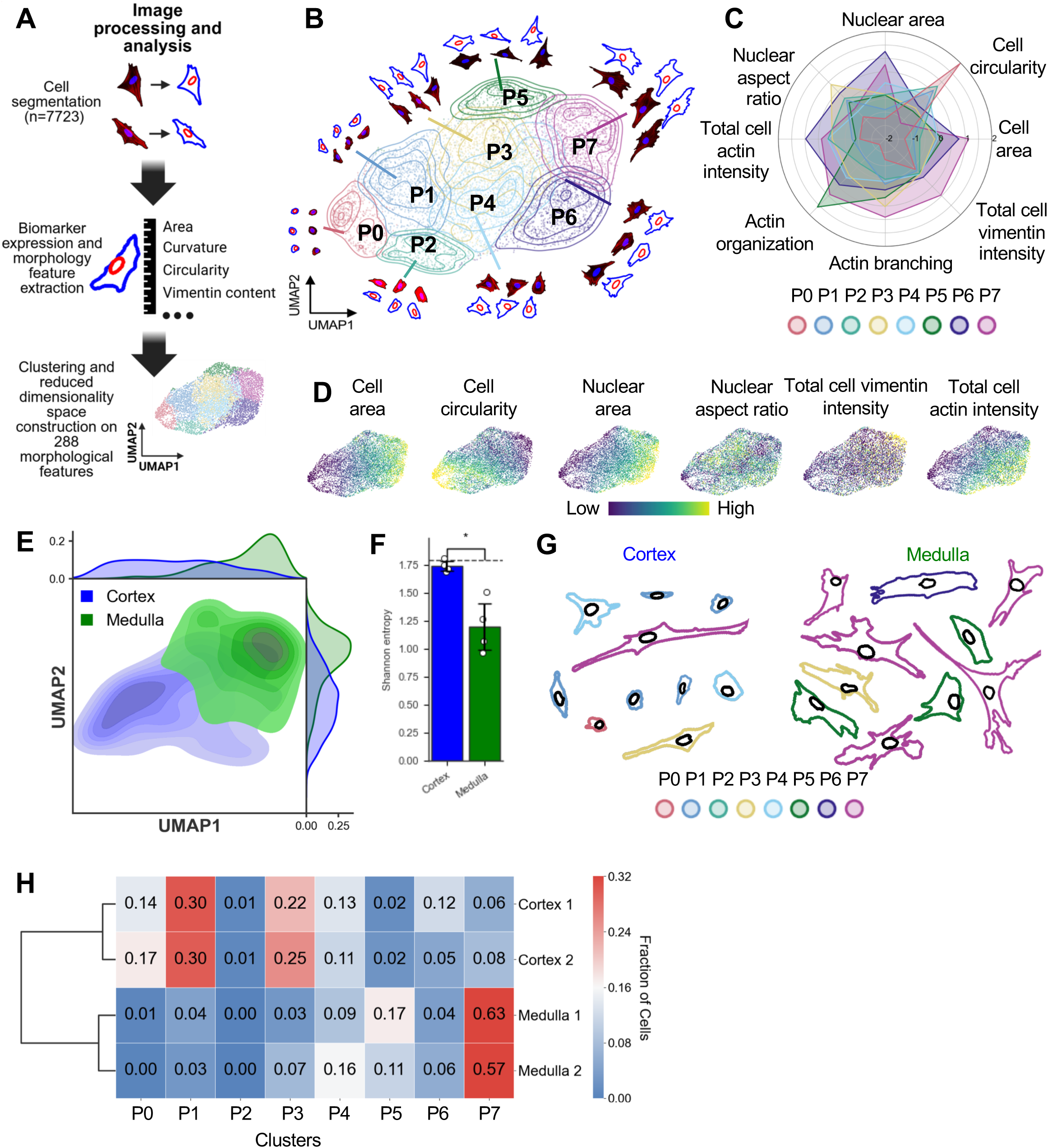
Single-cell morphological profiling distinguishes primate ovarian stromal populations and cortex from medulla. (**A**) Computational workflow for image processing and analysis. (**B**) UMAP embedding of 288 morphological features with eight k-means clusters overlaid and representative cell and nuclear morphologies for each cluster. (**C**) Radar plot of selected morphological and biomarker features averaged across clusters. (**D**) Selected morphological and biomarker features mapped onto the UMAP space. (**E**) Distribution of cortical and medullary cells across the UMAP. (**F**) Shannon entropy of cortical and medullary cells; each circle represents a replicate. (**G**) Randomly sampled cortical and medullary cell morphologies colored by k-means cluster. (**H**) Heatmap and dendrogram showing cluster abundance across cortical and medullary replicates.

We then applied dimensionality reduction and clustering methods to visualize cellular phenotypes and group similar cells into clusters. The resulting UMAP revealed substantial morphological diversity within the ovarian stroma, with similar cells located nearby in reduced-dimensional space (**Figure 2B**). Smaller, rounder cells tended to occupy the left side of the UMAP, whereas larger, more complex cells localized to the right. Unsupervised k-means clustering analysis identified eight distinct morphological clusters in rhesus macaque stromal cells, with example images showing the segmented cell and nuclear masks overlaid on the original DAPI and phalloidin channels (**Figure 2B**; additional examples in **Figure S1**). Clusters were designated P0 to P7 in order of increasing average cell size (**Figure S2A, D**), and each cluster showed a distinct pattern of morphological and cytoskeletal features (**Figures 2C, S2F**). Morphological gradients were also apparent across the UMAP, including increasing cell area from left to right (**Figure 2D**).

Although the UMAP was constructed using morphology alone, projecting single-cell expression data revealed patterns of F-actin and vimentin (**Figure 2D**). Vimentin and F-actin expressions generally increased with cell size. However, clusters 2 and 4 showed relatively high actin content despite their smaller size (**Figure S2B, C, E**). These patterns likely reflect both correlations among morphological features and shared biological properties captured by clustering. Future work may extend this approach to predict stromal cell identity and functional state, as shown in other systems such as cellular senescence and cancer (Kamat et al. 2025; Wu et al. 2020).

Importantly, cortex- and medulla-derived cells occupied different regions of the UMAP space (**Figure 2E**), consistent with the distinct tissue architecture observed *in situ* (**Figure 1B-D**). Cortical cells were broadly distributed across the UMAP, whereas medullary cells were enriched in the upper right region, which was characterized by larger cells with more complex F-actin architecture. Shannon entropy analysis confirmed significantly greater morphological diversity in cortex-derived cells than in medulla-derived cells (**Figure 2F**). Random sampling of cells from each region similarly showed that cortical cells exhibited a broader range of morphologies, including smaller cells (**Figure 2G**). Cluster distribution also differed by region, with cluster P7 enriched in medulla and clusters P1 and P3 enriched in cortex (**Figure 2H**). These patterns were consistent across technical replicates (**Figure S3C**). Together, these findings suggest that morphology may be used to infer the regional origin of dissociated ovarian stromal cells.

The observed differences between cortex and medulla likely reflect their distinct cellular composition and function. The cortex is stiffer, matrix-rich, and contains primordial follicles in an avascular environment, whereas the medulla is highly vascularized and supports growing follicles along with stromal and immune cells (Stewart et al. 2023; Tomida et al. 2025; Biswas et al. 2025; Laronda et al. 2015). Consistent with this interpretation, cortical cells showed lower vimentin content than did medullary cells within the same morphological cluster, despite similar F-actin levels (**Figure S3B**). This finding may indicate a greater contribution of epithelial cells in cortical samples, including ovarian surface epithelium, which typically has a smaller and rounder morphology (Devrukhkar et al. 2025; Dipali et al. 2026; Wang et al. 2020). The redistribution of cells across clusters further supports the idea that cortex and medulla contain functionally distinct stromal populations. For example, cluster P6 showed pronounced differences in actin and vimentin intensity between the two regions (**Figure S3B)**, suggesting that cells with similar overall morphology may still perform different functions depending on their ovarian location.

This approach also enabled cross-species comparison of ovarian stromal cells. Because we had previously analyzed the mouse ovarian stroma (Dipali et al. 2026), we compared mouse and rhesus macaque stromal phenotypes directly. Projecting one species’ UMAP into that of the other did not fully capture the morphological diversity present in both datasets (**Figures S4, S5**). Therefore, we generated a combined UMAP that better represented the full range of morphologies across species (**Figure 3A**). As in the primate-only analysis, we identified eight visually distinct clusters (C0–C7; **Figures 3B, S6**) and distinct morphological gradients across the space (**Figure 3C**). Mouse and rhesus macaque cells occupied overlapping but nonidentical regions of the UMAP and clustered differently overall, although the two species shared some morphologies, such as those in cluster 5 (**Figure 3D, E**). Because mice lack anatomically distinct cortex and medulla, spatial origin could not be assessed in the mouse dataset.

**Figure 3.**
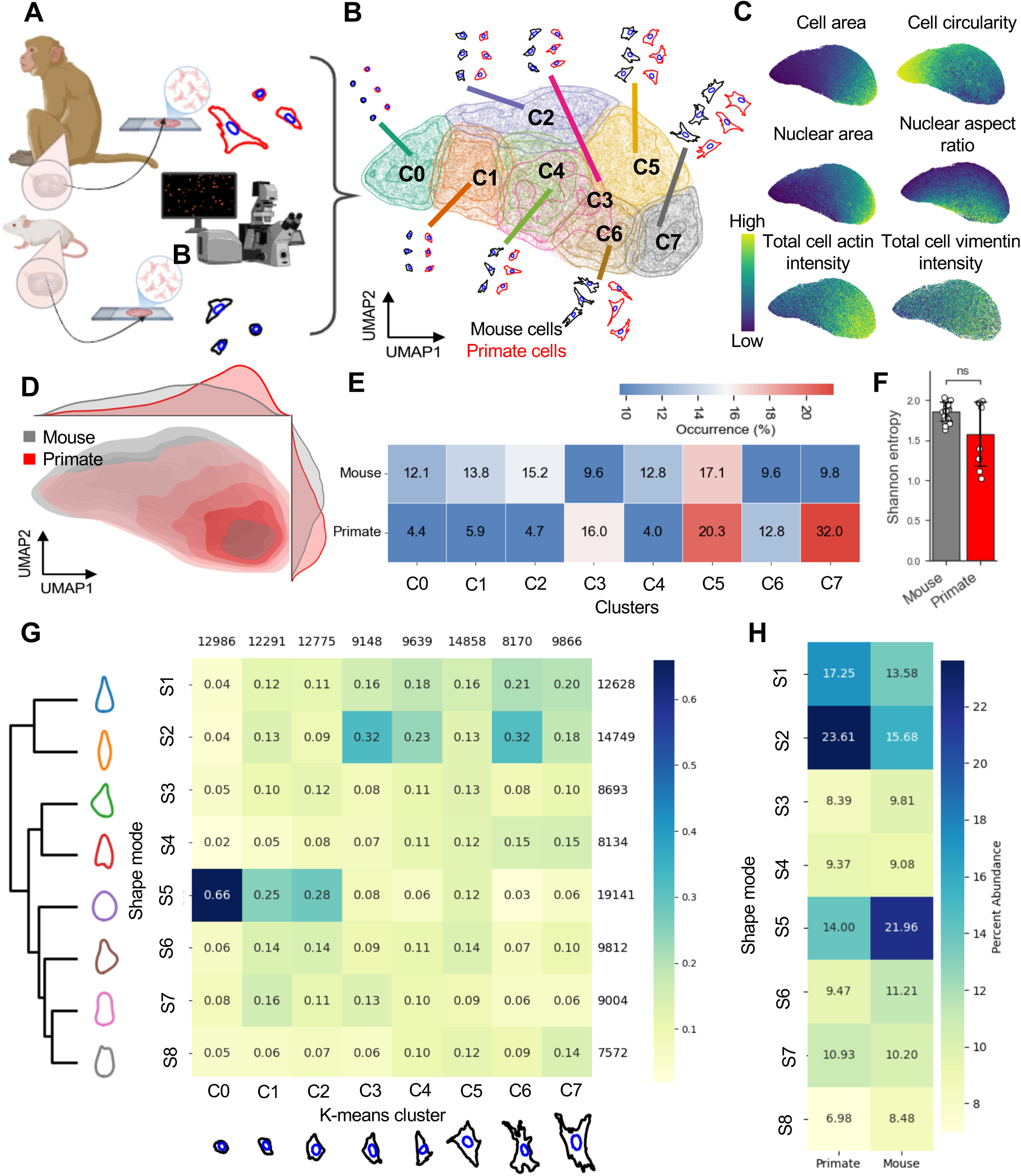
Cross-species comparison of mouse and primate ovarian stromal cells. (**A**) Workflow for integrated cross-species analysis. (**B**) Combined morphology space generated from mouse and rhesus macaque ovarian cells, with eight k-means clusters and representative morphologies from both species shown for each cluster. (**C**) Selected morphological and biomarker features mapped onto the UMAP space. (**D**) Distribution of mouse and primate cells across the UMAP. (**E**) Heatmap showing cluster abundance in mouse and primate cells. (**F**) Shannon entropy of mouse and primate cells; each circle represents a replicate. (**G**) Heatmap of the percentage of mouse and primate cells in each VAMPIRE shape mode. (**H**) Distribution of mouse and primate cells across VAMPIRE shape modes and k-means clusters. Cell counts for each row and column are indicated.

Overall, rhesus macaque cells were enriched in the larger-cell clusters, whereas mouse cells showed broader dispersion in the combined space (**Figures 3D, E, S4C**). Mouse cells also appeared more morphologically heterogeneous than primate cells (**Figure 3F**), although this observation may partly reflect the larger number of mouse cells analyzed and the greater number of mouse donors. Additional primate samples will be important for confirming these patterns, as only two rhesus macaques were available for this study. In future studies, a broader age range of mouse ovaries should be studied, as the current dataset included only reproductively young and older animals.

To distinguish the relative contributions of size and shape, we also applied the VAMPIRE framework, a size-agnostic method for comparing shape modes (Phillip et al. 2021). This analysis showed that mouse and rhesus macaque cells differed in their distribution across shape modes (**Figures 3G, H, S7A-C**). Thus, size alone does not explain the observed species differences. Primate cells tended to be longer and more spindle-shaped, whereas mouse cells were generally rounder (**Figure S7A, B**). Nuclear shape largely mirrored cell shape, with elongated cells typically containing elongated nuclei (**Figure S7D-F**). These findings indicate that both size and shape contribute to the morphological separation of mouse and primate ovarian stromal cells.

This study provides detailed single-cell morphological analysis of the primate ovarian stroma. The workflow enables high-resolution phenotyping of stromal cells and may be useful for future studies of ovarian development, follicle growth, ovulation, and tissue repair. More broadly, our cross-species analysis lays the groundwork for a mammalian ovarian stromal morphology atlas and may help translate findings from model organisms to humans. This approach could also be applied to ovarian development, cyclic remodeling, and disease states such as polyendocrine metabolic ovarian syndrome, endometriosis, and primary ovarian insufficiency. Finally, it may provide a useful platform for assessing stromal responses to therapeutic interventions, including anti-fibrotic treatments, while preserving single-cell heterogeneity. Overall, this work establishes a new single-cell perspective on mammalian ovarian stromal biology.

## Data Availability Statement

All data needed to evaluate the conclusions in the paper are present in the paper and/or the Supplementary Materials.

## Acknowledgments

We thank the members of the Phillip and Duncan labs for constructive feedback and for helping to develop the foundation of the morphological phenotyping methods. We acknowledge editorial and science writing support from the Johns Hopkins University Editorial Assistance Services Initiative (EASI), specifically Drs. Claire Levine and Courtney McQueen.

## Authors’ roles

AF, AC, MZ, FED, and JMP conceived the project and designed experiments; AF, AC, SSD, and PK performed the experiments and analyzed data; AF and JMP conceived analysis and optimized computational workflows; MZ provided primate ovary samples; AF, AC, FED, and JMP wrote the initial manuscript; FED and JMP supervised the study; all authors edited and approved the final manuscript draft.

## Funding

We acknowledge financial support from the National Institutes of General Medical Sciences R35 GM157099 (JMP), the Salisbury Family and Center for Innovative Medicine Human Aging Program (JMP is a 2024 HAP scholar), and the National Science Foundation GRFP (AF).

## Conflict of interest

The authors declare that they have no conflicts of interest.

## Notes

### Competing Interest Statement

The authors have declared no competing interest.

