## Supplementary Information for "Comparative single-cell analysis reveals morphological heterogeneity in the mammalian ovarian stroma"

### Comparative single-cell morphology analysis reveals a novel role of cellular heterogeneity in the mammalian ovarian stroma


Abigail Fennell[1,2], Aubrey Converse[3], Shweta S. Dipali[3], Pratik Kamat[2,4], Mary Zelinski[5], Francesca E. Duncan[3], Jude M. Phillip[1,2,4,6,7,8]*

[1]Department of Biomedical Engineering, Whiting School of Engineering, Johns Hopkins University, Baltimore, MD, USA,21218

[2]Institute for Nanobiotechnology, Whiting School of Engineering, Johns Hopkins University, Baltimore, MD, USA, 21218

[3]Department of Obstetrics and Gynecology, Feinberg School of Medicine, Northwestern University, Chicago, IL, USA, 60611

[4]Department of Chemical and Biomolecular Engineering, Whiting School of Engineering, Johns Hopkins University, Baltimore, MD, USA, 21218

[5]Oregon National Primate Research Center, Beaverton, OR, USA, 97006

[6]Department of Oncology, Sidney Kimmel Comprehensive Cancer Center, Johns Hopkins School of Medicine, Baltimore, MD, USA, 21231

[7]Translational Therapeutics and Regenerative Engineering Center, Johns Hopkins School of Medicine, Baltimore, MD, USA, 21231

[8]Johns Hopkins Center for Microphysiological Systems, Johns Hopkins University, Baltimore, MD, USA, 21231

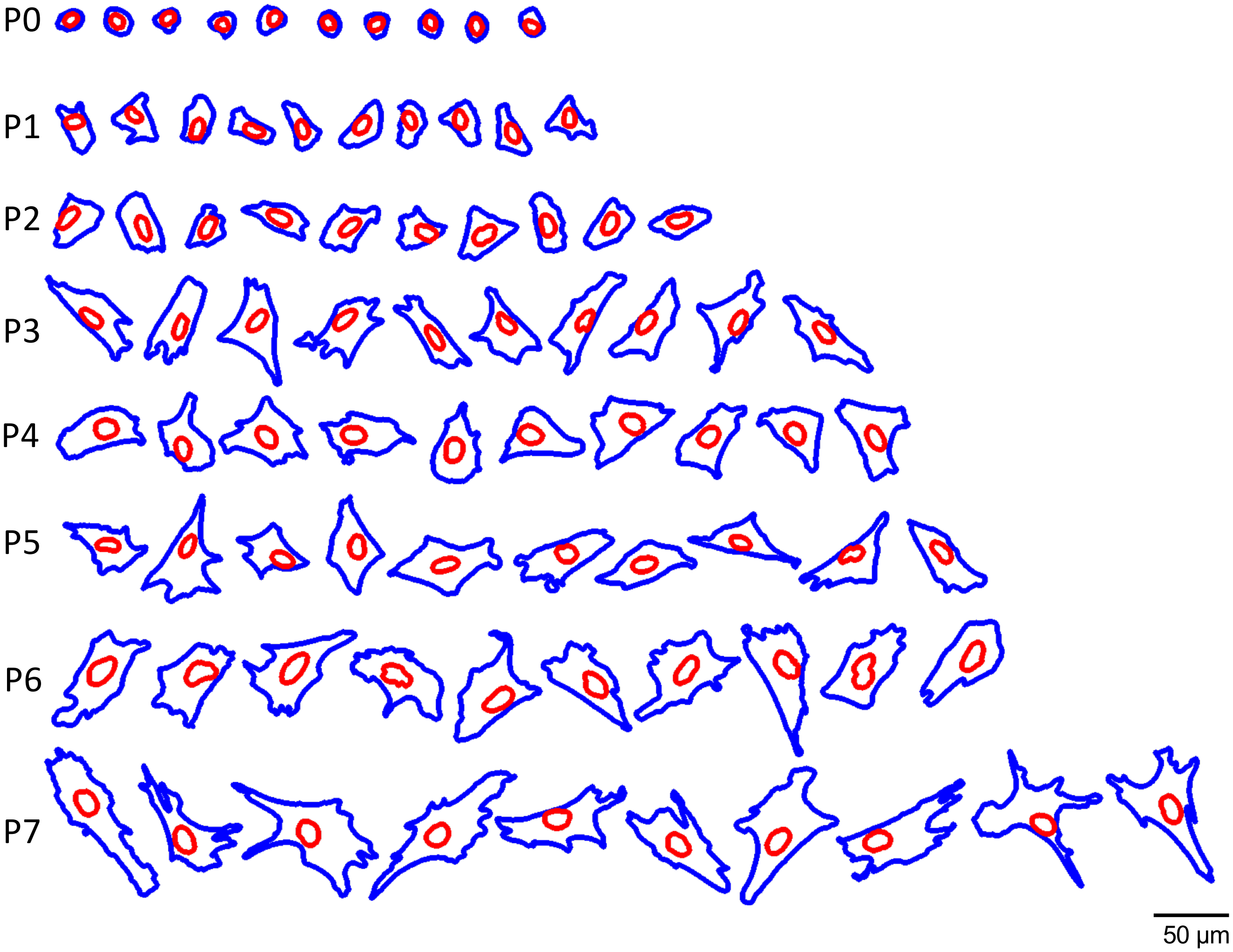


S1

**S1**. Additional representative morphologies for nonhuman primate clusters. Additional representative morphologies for each k-means cluster within the morphological space defined by rhesus macaque ovarian stromal cells.

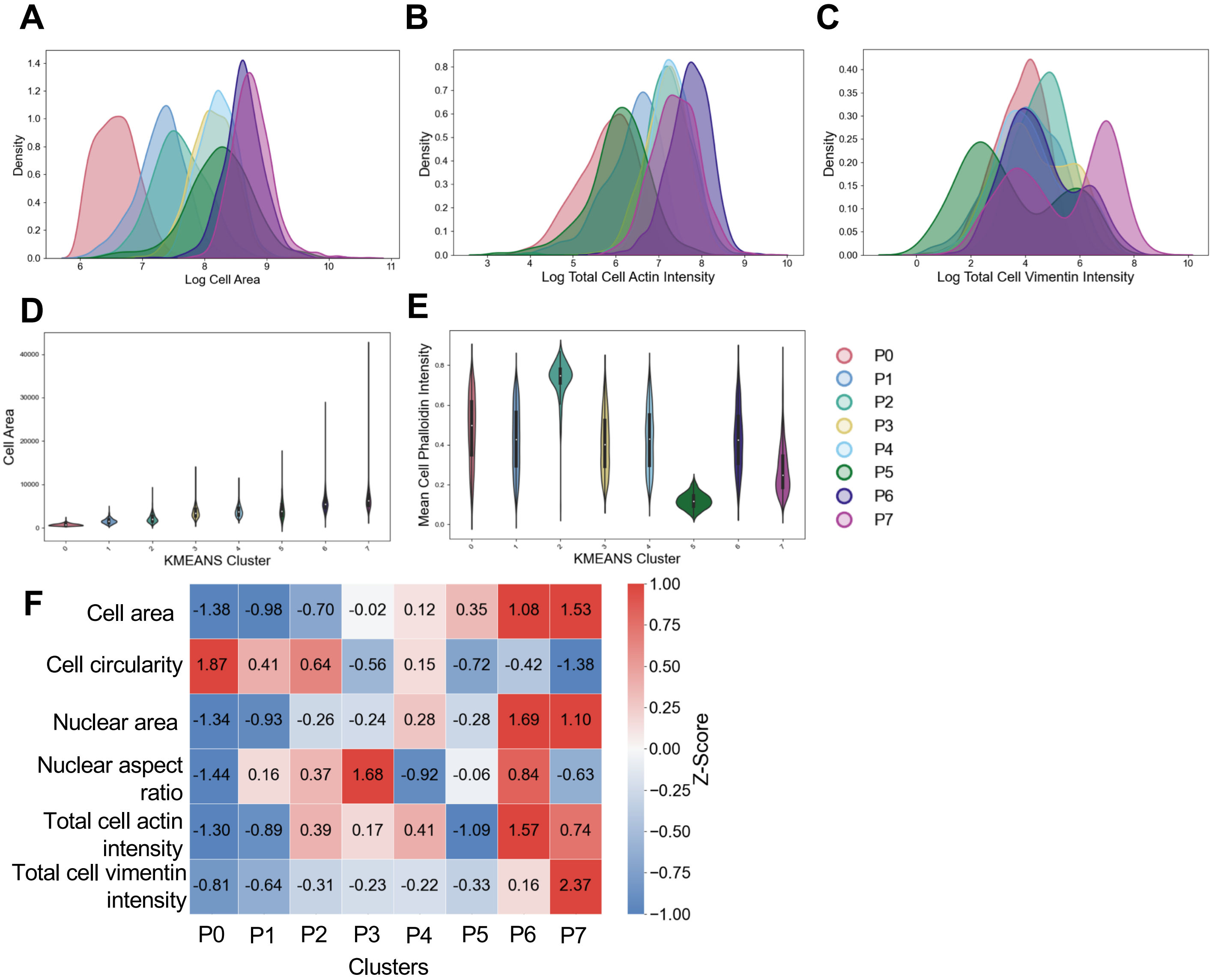

A
Density
0.0 0.2 0.4 0.6 0.8 1.0 1.2 1.4
6 7 8 9 10 11
Log Cell Area
B
Density
0.0 0.1 0.2 0.3 0.4 0.5 0.6 0.7 0.8
3 4 5 6 7 8 9 10
Log Total Cell Actin Intensity
C
Density
0.00 0.05 0.10 0.15 0.20 0.25 0.30 0.35 0.40
0 2 4 6 8 10
Log Total Cell Vimentin Intensity
D
Cell Area
0 10000 20000 30000 40000
0 1 2 3 4 5 6 7
KMEANS Cluster
E
Mean Cell Phalloidin Intensity
0.0 0.2 0.4 0.6 0.8
0 1 2 3 4 5 6 7
KMEANS Cluster
P0
P1
P2
P3
P4
P5
P6
P7
F
Cell area -1.38 -0.98 -0.70 -0.02 0.12 0.35 1.08 1.53
Cell circularity 1.87 0.41 0.64 -0.56 0.15 -0.72 -0.42 -1.38
Nuclear area -1.34 -0.93 -0.26 -0.24 0.28 -0.28 1.69 1.10
Nuclear aspect ratio -1.44 0.16 0.37 1.68 -0.92 -0.06 0.84 -0.63
Total cell actin intensity -1.30 -0.89 0.39 0.17 0.41 -1.09 1.57 0.74
Total cell vimentin intensity -0.81 -0.64 -0.31 -0.23 -0.22 -0.33 0.16 2.37
P0 P1 P2 P3 P4 P5 P6 P7
Clusters
1.00 0.75 0.50 0.25 0.00 −0.25 −0.50 −0.75 −1.00
Z-Score


S2

**S2**. Additional feature distributions in the primate morphology space. (**A**) Kernel density estimation of the log10 transformed cell areas by k-means cluster. (**B**) Distributions of actin intensity by cluster obtained by using kernel density estimation. (**C**) Distributions of vimentin intensity by cluster obtained by using kernel density estimation. (**D**) Violin plots of cell area across k-means clusters (clusters were ordered by increasing cell area from 0 to 7). (**E**) Violin plots of average actin intensity within cells by k-means clusters. (**F**) Heatmap of relative values of select morphological and biomarker features for each k-means cluster. Each feature is normalized via z scoring.

**A**

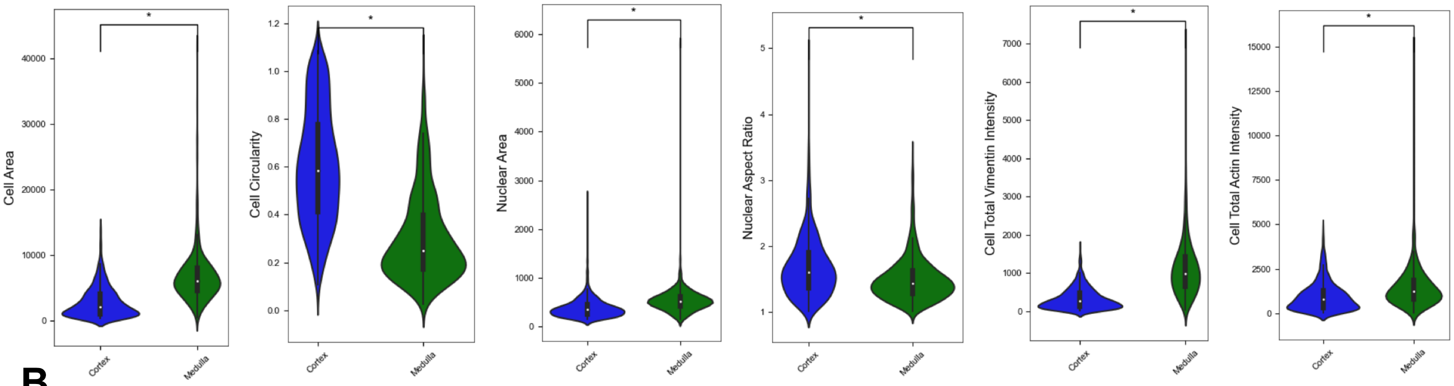

Cell Area
0
10000
20000
30000
40000
*
Cortex
Medulla
Cell Circularity
0.0
0.2
0.4
0.6
0.8
1.0
1.2
*
Cortex
Medulla
Nuclear Area
0
1000
2000
3000
4000
5000
6000
*
Cortex
Medulla
Nuclear Aspect Ratio
1
2
3
4
5
*
Cortex
Medulla
Cell Total Vimentin Intensity
0
1000
2000
3000
4000
5000
6000
7000
*
Cortex
Medulla
Cell Total Actin Intensity
0
2500
5000
7500
10000
12500
15000
*
Cortex
Medulla


**B**

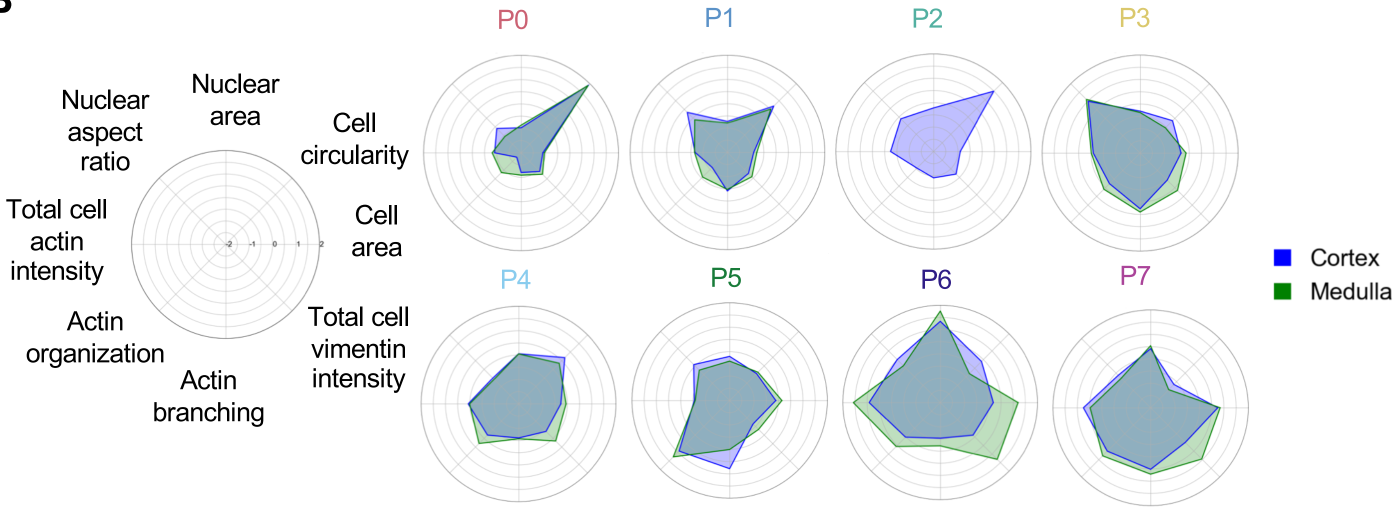

Nuclear area
Cell circularity
Cell area
Total cell vimentin intensity
Actin branching
Actin organization
Total cell actin intensity
Nuclear aspect ratio
-2 -1 0 1 2
P0
P1
P2
P3
P4
P5
P6
P7
Cortex
Medulla


**C**

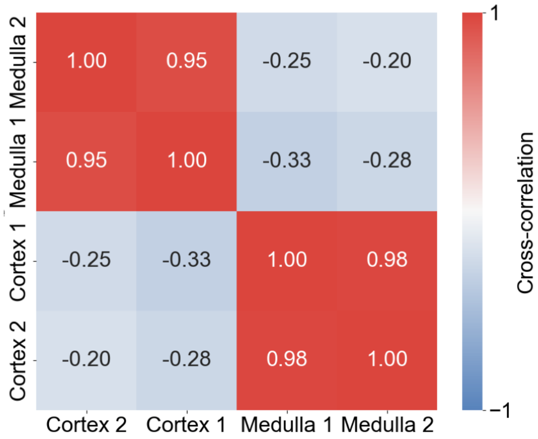

Medulla 2
Medulla 1
Cortex 1
Cortex 2
1.00 0.95 -0.25 -0.20
0.95 1.00 -0.33 -0.28
-0.25 -0.33 1.00 0.98
-0.20 -0.28 0.98 1.00
Cortex 2
Cortex 1
Medulla 1
Medulla 2
1
−1
Cross-correlation


S3

**S3**. Comparison of cortical and medullary cell features. (**A**) Violin plots of select morphological and biomarker features (cell area, cell circularity, nuclear aspect ratio, nuclear area, and total cell vimentin intensity) for ovarian cortical and medullary cells. Statistics are a two-sided Mann-Whitney U test on replicates for each condition. (**B**) Radar plots of cell profiles for selected morphological and biomarker features for both cortical and medullary cells by cluster (Z scored across each feature). (**C**) Heatmap of pairwise Pearson correlations between cortical and medullary samples based on distributions of cells across eight k-means clusters, with cell counts computed per cluster and correlated across cortical and medullary replicates.

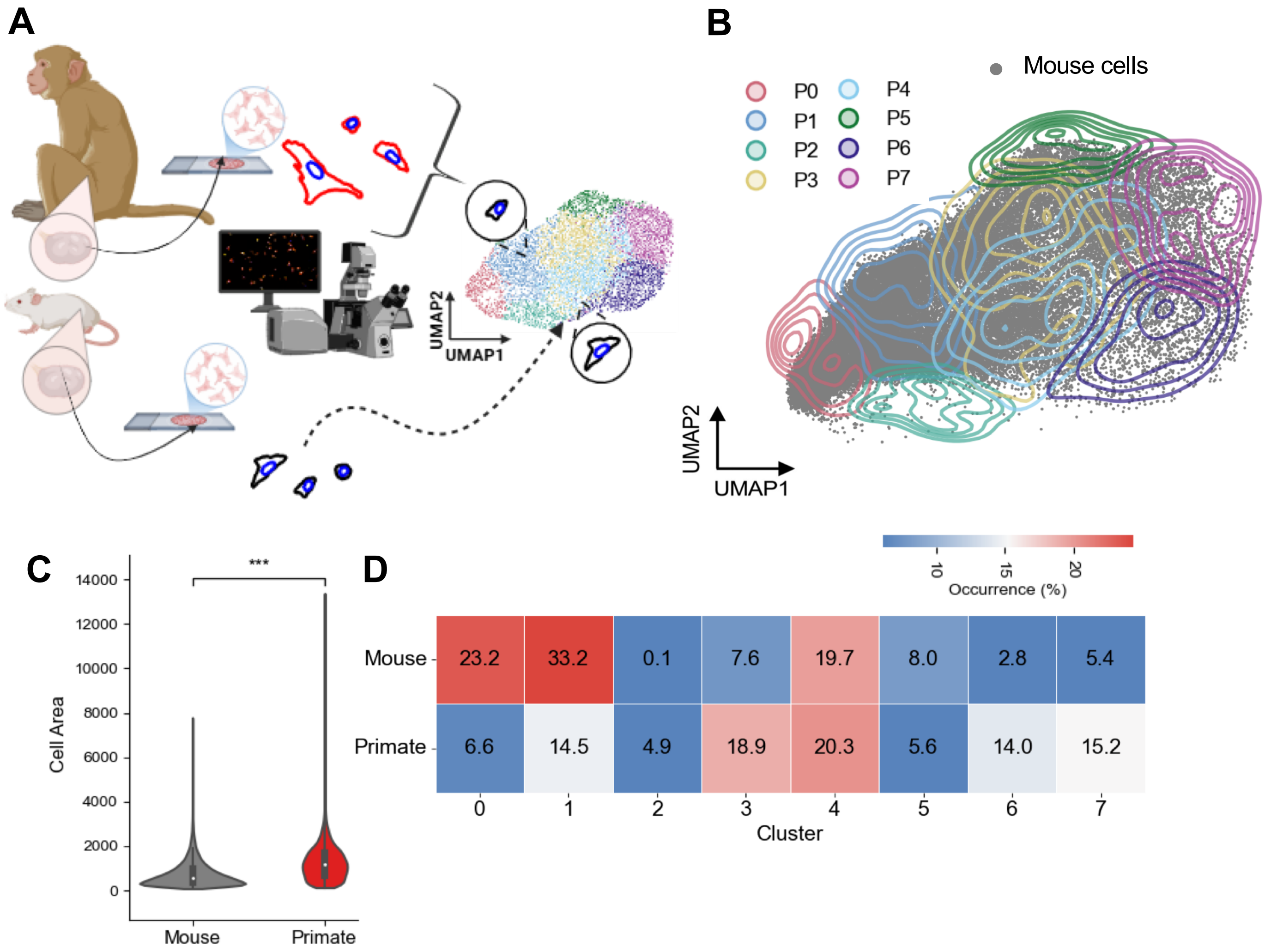

A
UMAP2
UMAP1
B
Mouse cells
P0
P1
P2
P3
P4
P5
P6
P7
UMAP2
UMAP1
C
***
Cell Area
14000
12000
10000
8000
6000
4000
2000
0
Mouse
Primate
D
10 15 20
Occurrence (%)
Mouse 23.2 33.2 0.1 7.6 19.7 8.0 2.8 5.4
Primate 6.6 14.5 4.9 18.9 20.3 5.6 14.0 15.2
0 1 2 3 4 5 6 7
Cluster


S4

**S4**. Projection of mouse cells into nonhuman primate morphology space. (**A**) Workflow schematic illustrates measurement of mouse and primate ovarian morphologies, then projection of mouse ovarian cells into a reduced dimensionality space created with primate cells. Created in BioRender. (**B**) Mouse ovarian stromal cells projected into UMAP space derived from primate ovarian stromal cell morphologies. (**C**) Violin plot of cell areas for mouse and primate cells, with significance determined by two-sided Mann-Whitney U test ($p=4.48e-06$). (**D**) Heatmap of fractional abundance of primate and mouse cells in each cluster using k-means derived from only primate ovarian cells.

**A**

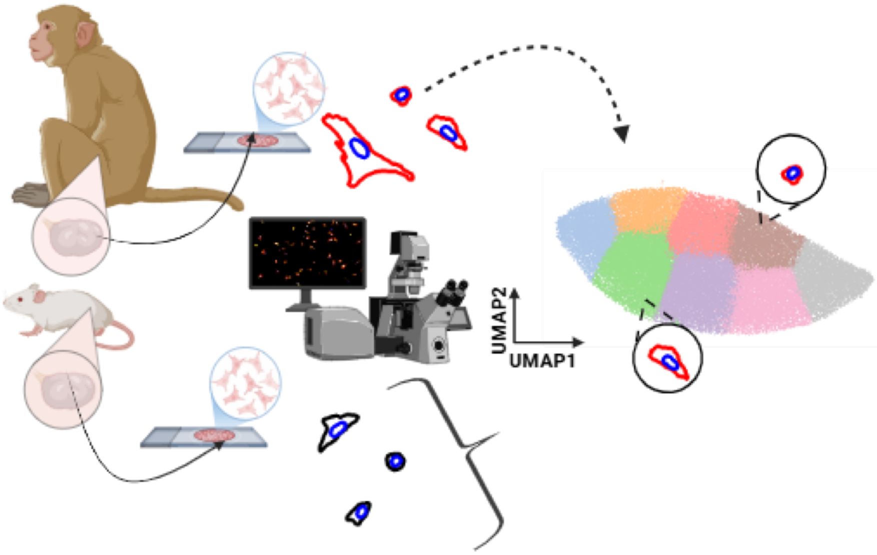

UMAP2
UMAP1


**B**

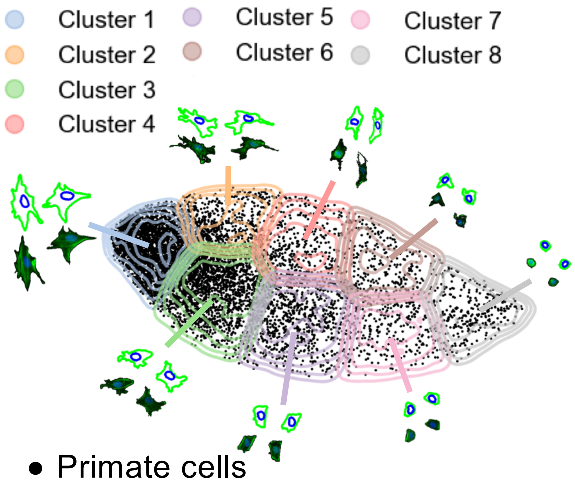

Cluster 1
Cluster 2
Cluster 3
Cluster 4
Cluster 5
Cluster 6
Cluster 7
Cluster 8
● Primate cells


**C**

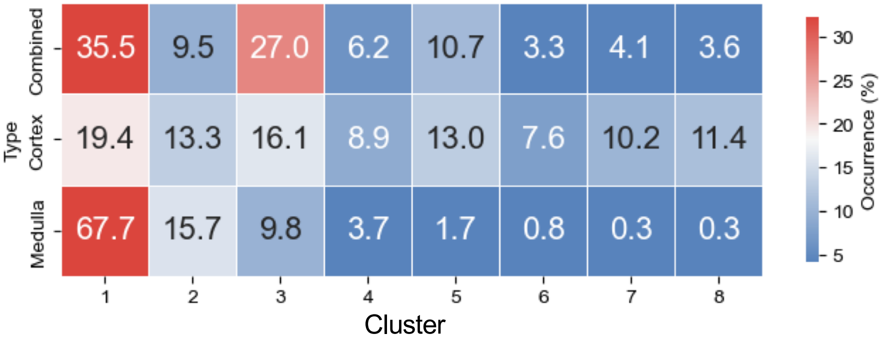

Type
Combined 35.5 9.5 27.0 6.2 10.7 3.3 4.1 3.6
Cortex 19.4 13.3 16.1 8.9 13.0 7.6 10.2 11.4
Medulla 67.7 15.7 9.8 3.7 1.7 0.8 0.3 0.3
1 2 3 4 5 6 7 8
Cluster
Occurrence (%)
30
25
20
15
10
5

**S5**. Projection of nonhuman primate (NHP) cells into mouse morphology space. (**A**) Workflow schematic illustrates measurement of mouse and primate ovarian morphologies, then projection of primate ovarian cells into a reduced dimensionality space created with mouse cells. Created in BioRender. (**B**) Location of primate cells when projected into the mouse UMAP space. (**C**) Distribution of primate cells by k-means cluster when projected into the mouse UMAP space..

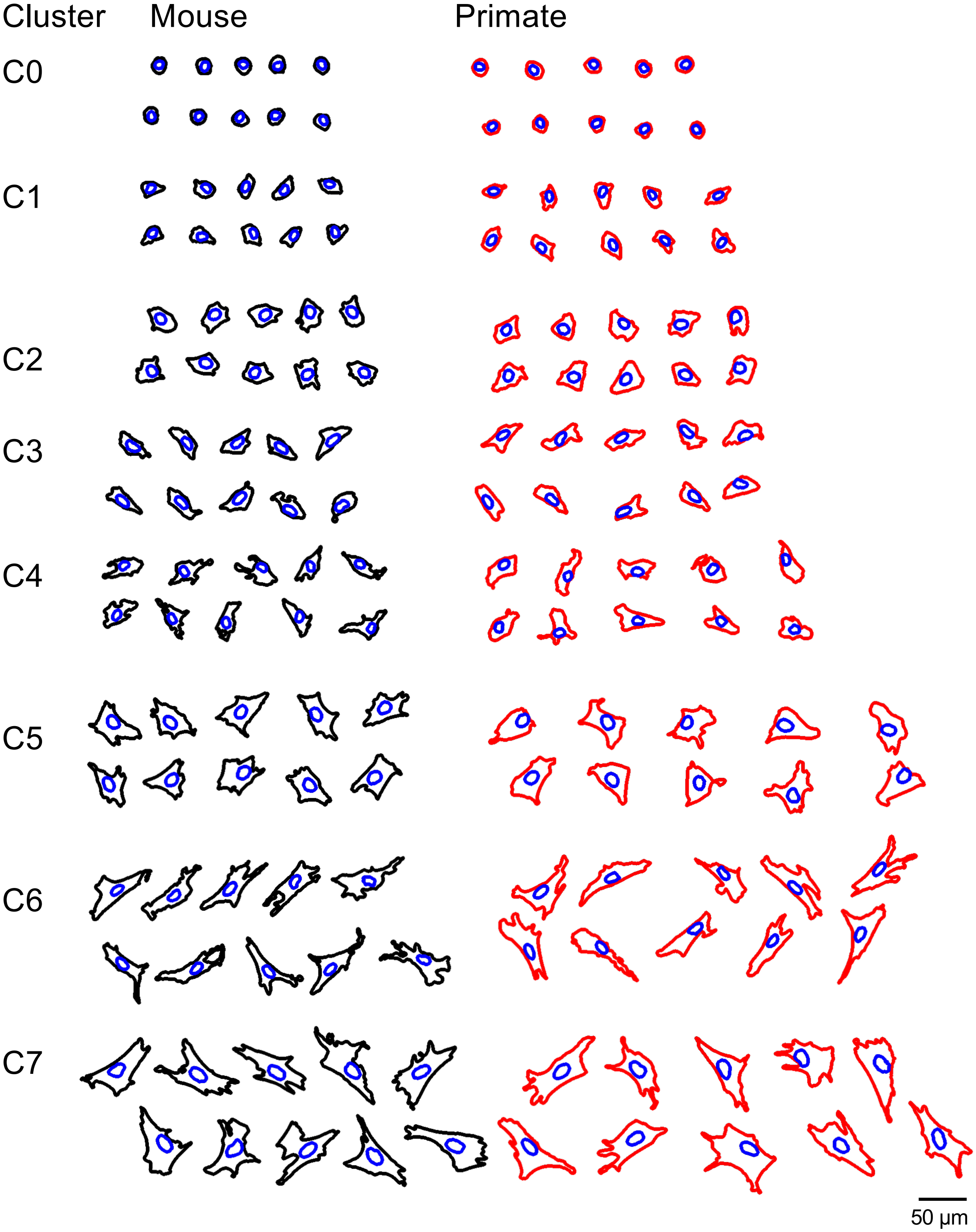

Cluster
Mouse
Primate
C0
C1
C2
C3
C4
C5
C6
C7
50 µm

**S6**. Additional representative morphologies for combined nonhuman primate and mouse morphological space. Additional representative morphologies of both mouse and primate cells within the UMAP and k-means clusters derived from combining the cellular morphologies of both species.

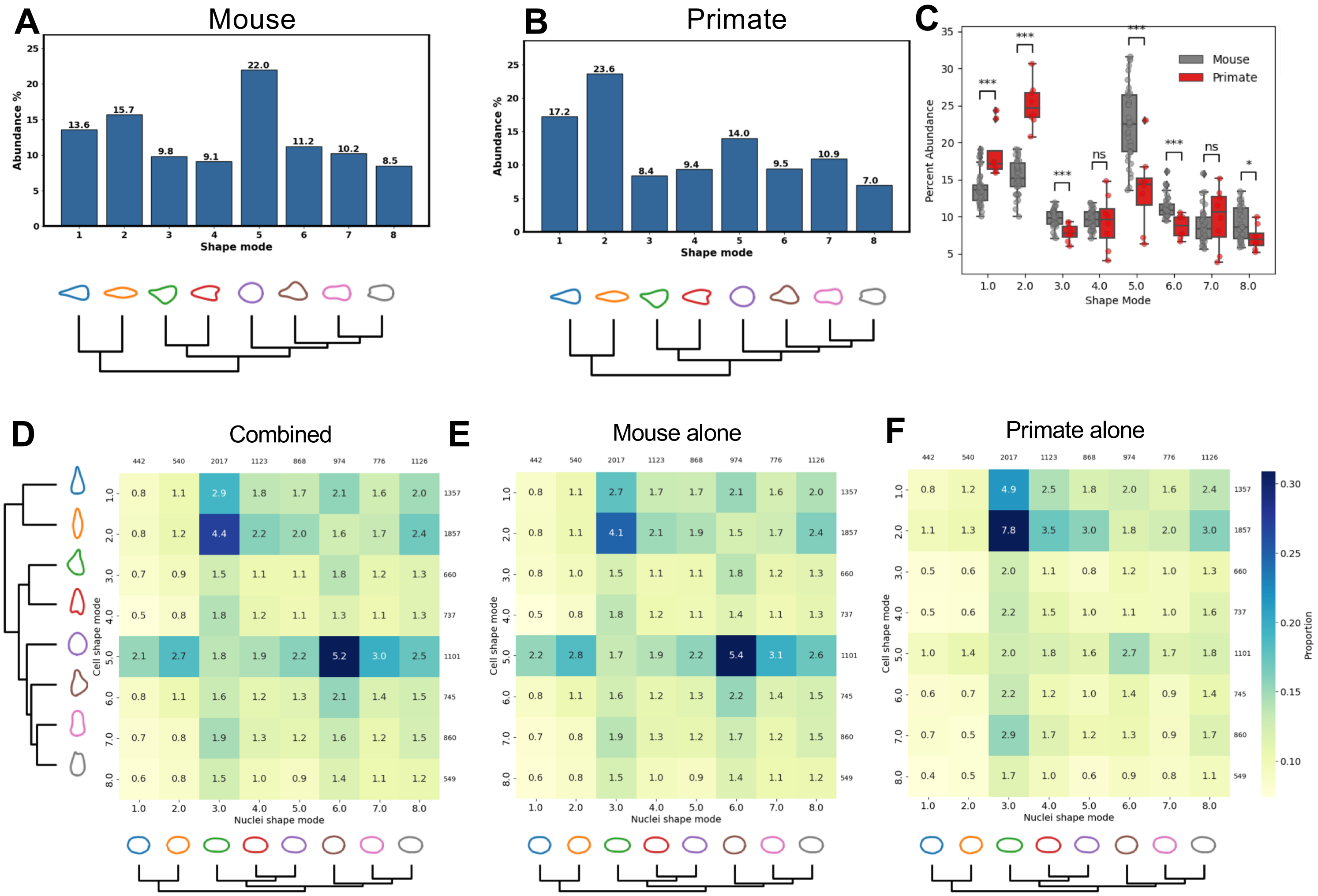

A
Mouse
Abundance %
0 5 10 15 20 25
13.6 15.7 9.8 9.1 22.0 11.2 10.2 8.5
1 2 3 4 5 6 7 8
Shape mode
B
Primate
Abundance %
0 5 10 15 20 25
17.2 23.6 8.4 9.4 14.0 9.5 10.9 7.0
1 2 3 4 5 6 7 8
Shape mode
C
Percent Abundance
5 10 15 20 25 30 35
Mouse
Primate
*** *** *** ns *** *** ns *
1.0 2.0 3.0 4.0 5.0 6.0 7.0 8.0
Shape Mode
D
Combined
Cell shape mode
442 540 2017 1123 868 974 776 1126
1.0 0.8 1.1 2.9 1.8 1.7 2.1 1.6 2.0 1357
2.0 0.8 1.2 4.4 2.2 2.0 1.6 1.7 2.4 1857
3.0 0.7 0.9 1.5 1.1 1.1 1.8 1.2 1.3 660
4.0 0.5 0.8 1.8 1.2 1.1 1.3 1.1 1.3 737
5.0 2.1 2.7 1.8 1.9 2.2 5.2 3.0 2.5 1101
6.0 0.8 1.1 1.6 1.2 1.3 2.1 1.4 1.5 745
7.0 0.7 0.8 1.9 1.3 1.2 1.6 1.2 1.5 860
8.0 0.6 0.8 1.5 1.0 0.9 1.4 1.1 1.2 549
1.0 2.0 3.0 4.0 5.0 6.0 7.0 8.0
Nuclei shape mode
E
Mouse alone
Cell shape mode
442 540 2017 1123 868 974 776 1126
1.0 0.8 1.1 2.7 1.7 1.7 2.1 1.6 2.0 1357
2.0 0.8 1.1 4.1 2.1 1.9 1.5 1.7 2.4 1857
3.0 0.8 1.0 1.5 1.1 1.1 1.8 1.2 1.3 660
4.0 0.5 0.8 1.8 1.2 1.1 1.4 1.1 1.3 737
5.0 2.2 2.8 1.7 1.9 2.2 5.4 3.1 2.6 1101
6.0 0.8 1.1 1.6 1.2 1.3 2.2 1.4 1.5 745
7.0 0.7 0.8 1.9 1.3 1.2 1.7 1.2 1.5 860
8.0 0.6 0.8 1.5 1.0 0.9 1.4 1.1 1.2 549
1.0 2.0 3.0 4.0 5.0 6.0 7.0 8.0
Nuclei shape mode
F
Primate alone
Cell shape mode
442 540 2017 1123 868 974 776 1126
1.0 0.8 1.2 4.9 2.5 1.8 2.0 1.6 2.4 1357
2.0 1.1 1.3 7.8 3.5 3.0 1.8 2.0 3.0 1857
3.0 0.5 0.6 2.0 1.1 0.8 1.2 1.0 1.3 660
4.0 0.5 0.6 2.2 1.5 1.0 1.1 1.0 1.6 737
5.0 1.0 1.4 2.0 1.8 1.6 2.7 1.7 1.8 1101
6.0 0.6 0.7 2.2 1.2 1.0 1.4 0.9 1.4 745
7.0 0.7 0.5 2.9 1.7 1.2 1.3 0.9 1.7 860
8.0 0.4 0.5 1.7 1.0 0.6 0.9 0.8 1.1 549
1.0 2.0 3.0 4.0 5.0 6.0 7.0 8.0
Nuclei shape mode
Proportion
0.30 0.25 0.20 0.15 0.10


S7

**S7**. Size-agnostic analysis of combined mammalian ovarian stromal space using VAMPIRE. (**A**) Distribution of mouse cells into eight cell shape modes as determined by VAMPIRE processing. (**B**) Distribution of primate cells into eight cell shape modes as determined by VAMPIRE processing. (**C**) Comparative boxplots of mouse and primate proportions of cells in the eight cell shape modes. *$p<0.05$, ** $p<0.01$, ***$p<0.001$; ns, not significantly different. (**D-F**) Proportions of mouse and primate cells combined (**D**), mouse cells alone (**E**), and primate cells alone (**F**) in VAMPIRE analysis cell shape modes within each of the VAMPIRE nuclei shape modes. Cell counts for each row and column are listed.
